# Postmortem human brain transcriptomics links alterations synaptic and neurodevelopmental pathways to hoarding disorder

**DOI:** 10.64898/2026.12.03.771157

**Authors:** Benjamin R. Williams, Madeline K. Fish, Mackenzie C. Gamble, Samara J. Vilca, Jake Valeri, Carolyn I. Rodriguez, Ryan W. Logan

## Abstract

Hoarding disorder (HD) is a common and debilitating psychiatric condition for which effective treatments remain limited. Neuroimaging studies implicate the fronto-cingulate network in HD, particularly during the discard-related decision-making that is central to the disorder, yet the molecular mechanisms underlying these circuit-level alterations are unknown. Here we performed bulk RNA-sequencing of postmortem anterior cingulate cortex (ACC) and dorsolateral prefrontal cortex (DLPFC) from individuals with HD (n = 5) and matched unaffected comparison subjects (n = 5). In the DLPFC, 222 genes were differentially expressed at a false discovery rate < 0.05 (155 upregulated, 67 downregulated). No genes in the ACC met this threshold; an exploratory analysis using a nominal significance threshold identified 627 genes. Rank-based analysis demonstrated concordant patterns of upregulation and downregulation across the two regions, with 7 genes upregulated and 3 genes downregulated in both. Pathway analysis implicated genes involved in synaptic organization, neurodevelopment, and neuroimmune signaling. To our knowledge, this is the first transcriptomic study of any brain region in HD. These findings provide an initial molecular framework for hoarding pathology and a resource for generating mechanistic hypotheses.

## 1. Introduction

Hoarding disorder (HD) is a debilitating and understudied psychiatric condition with an estimated global prevalence of 2–6% [1–3]. The DSM-5-TR defines HD as persistent difficulty discarding possessions, resulting in the accumulation of clutter that congests living areas [4]. Hoarding symptoms impair daily living especially social and occupational activities, and prolonged hoarding behaviors pose health and safety risks to individuals, family members, and communities [5, 6]. HD is also associated with cognitive impairment, impaired decision-making, loneliness, and suicidality [7–10]. Current treatments, including cognitive behavioral therapy for HD, provide only partial symptom relief, and most patients continue to meet diagnostic criteria for HD despite treatment [11]. Moreover, the neurobiological and cellular substrates of hoarding symptoms remain poorly understood, hindering the development of improved therapeutics.

Neuroimaging studies have implicated the fronto-cingulate network in hoarding pathology. Individuals with hoarding symptoms display decreased resting glucose metabolism in the anterior cingulate cortex (ACC), yet the ACC becomes hyperactive when patients with HD decide whether to keep or discard their own possessions [8, 12, 13]. The dorsolateral prefrontal cortex (DLPFC) is anatomically and functionally linked to the ACC, and patients with HD display altered DLPFC activation during decision-making tasks, particularly during distress-associated discarding decisions [14–17]. Preliminary clinical studies suggest that neuromodulation of the DLPFC reduces hoarding symptoms [18, 19]. However, neuromodulatory therapies such as transcranial magnetic stimulation are costly and often inaccessible, particularly for patients living in rural areas [20–22].

Beyond behavioral and neuromodulatory interventions, limited evidence suggests that psychotropic medications may reduce hoarding symptoms. In small open-label studies, selective serotonin reuptake inhibitors reduced hoarding symptoms in roughly 50% of treated patients [23, 24]. Whether other neurotransmitter systems are involved, and which biological processes confer susceptibility to altered neurotransmission in HD, remains unknown. Postmortem transcriptomic studies have provided insight into the molecular pathology of related conditions; for example, synapse-associated genes are altered in the striatum of individuals with obsessive-compulsive disorder (OCD) [25]. However, no transcriptomic studies of brain tissue in HD have been reported. Here, we present the first study of transcriptomic alterations in postmortem brain tissue from donors with HD on the ACC and DLPFC.

## 2. Methods

### Human Subjects

Fresh-frozen deidentified postmortem brain tissue was obtained through the NIH NeuroBioBank. Each subject meeting DSM-IV-TR diagnostic criteria for HD (n = 5) was matched with an unaffected comparison subject (n = 5) for sex and race, and as closely as possible for age, postmortem interval (PMI), and RNA integrity number (RIN) (**Table 1 and Supplementary Table 1**). Anatomical landmarks were used to identify the right-hemisphere ACC (Brodmann area 32; BA32) and DLPFC (Brodmann area 46; BA46) on fresh-frozen coronal tissue blocks (Mai, J.K. et al., 2016). Frozen tissue (∼50 mg) was collected aseptically using a cryostat, and all tissue was stored at −80 °C until RNA isolation.

**Table 1.** Summary of human subjects’ demographic and tissue characteristics. Values are presented as sample size, *n*, or mean ± SD. PMI, postmortem interval; RIN, RNA integrity number.

| **Characteristic** | **Unaffected Comparison, n = 5** | **Hoarding Disorder, n = 5** |
|---|---|---|
| Age, Years | 55 ± 5.8 | 55 ± 4.6 |
| Sex |  |  |
| Male | 4 | 4 |
| Female | 1 | 1 |
| Race |  |  |
| White | 5 | 5 |
| PMI, Hours | 17.6 ± 6.2 | 17.9 ± 5.5 |
| RIN | 6.6 ± 1.5 | 7.1 ± 2.4 |

### RNA Isolation and Sequencing

Fresh-frozen ACC and DLPFC tissue (∼25 mg) was homogenized mechanically in 1 mL of TRIzol (Invitrogen, Carlsbad, CA, USA) using glass Dounce tissue grinders and pestles (DWK Life Sciences, Millville, NJ, USA). Total RNA was extracted using the RNeasy Lipid Tissue Mini Kit (Qiagen, Germantown, MD, USA) according to the manufacturer’s protocol.

Paired-end FASTQ files from two sequencing lanes per sample were concatenated prior to alignment. Reads were aligned to the human reference genome (GRCh38/hg38) using HISAT2 (v2.2.1) with splice site and exon annotations from GENCODE v43 to enable splice-aware mapping [26]. A HISAT2 genome index was constructed from the reference genome FASTA together with splice site and exon definitions extracted from GENCODE v43. Aligned reads were coordinate-sorted and indexed using SAMtools [27].

Gene-level read counts were generated using featureCounts (Subread v1.6.2) [28]. Read assignment was performed in paired-end mode, requiring both mates to be mapped, excluding chimeric read pairs, and retaining multi-mapping reads. Counts were summarized at the gene level using a SAF-format annotation derived from GENCODE v43 that included both exonic and intronic intervals per gene to capture mature mRNA and pre-mRNA signal.

### Count matrix preprocessing and gene annotation

Downstream analyses were performed in R (v4.4.1). Sample identifiers were standardized and merged with clinical and tissue metadata. Genes mapping to mitochondrial DNA (chrM) and the Y chromosome were excluded prior to differential expression analyses to reduce potential confounding from mitochondrial heterogeneity and sex-linked expression. Gene annotations, including gene symbols and gene biotype classifications, were obtained from GENCODE v43.

### Differential expression analysis

Differential expression analyses were performed separately for BA46 and BA32 using the limma-voom framework with surrogate variable analysis (SVA) to account for unmeasured technical and biological variation [29–31]. Lowly expressed genes were filtered using the edgeR filterByExpr() function with default settings, retaining genes with sufficient counts in at least the smallest diagnostic group (n = 5). After filtering, 20,826 genes in BA46 (DLPFC) and 21,260 genes in BA32 (ACC) were retained for analysis (20,555 genes were tested in both regions). Library size normalization factors were estimated using the trimmed mean of M-values (TMM) method [32].

Normalized counts were transformed to log2 counts-per-million (log2-CPM) with precision weights using voomWithQualityWeights() to model the mean-variance relationship in RNA-seq counts while allowing sample-specific weighting [33]. Linear models were fit using lmFit(), and empirical Bayes moderation was applied using eBayes with robust estimation enabled [30].

### Model specification and surrogate variables

For each region, the primary model included diagnosis (HD vs unaffected comparison [CTL]), age, RNA Integrity Number (RIN), and postmortem interval (PMI, hours) as covariates, with estimated surrogate variables included to capture unmeasured variation:

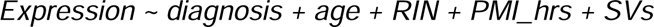

Surrogate variables were estimated using the sva() function applied to voom-transformed expression values [31]. The number of surrogate variables was determined using the Buja–Eyuboglu (BE) procedure as implemented in the num.sv() function of the sva package; one surrogate variable was identified in each region. Sex was not included as a model covariate because the cohort contained only two female individuals and diagnostic groups were matched on sex. Although HD and comparison subjects were selected as matched pairs, pair was not included in the model: when modeled as a blocking factor, estimated within-pair correlations were negative, and when modeled as a fixed effect, too few residual degrees of freedom remained to estimate surrogate variables.

### Multiple testing correction and significance criteria

For each region, two multiple testing metrics were computed and included in result tables for transparency. Benjamini–Hochberg adjusted P values were obtained from limma’s topTable output (default BH procedure) [34]. In addition, expression-aware within-region q-values were estimated using lm_qvalue() from the swfdr package by modeling the proportion of null hypotheses as a function of average expression (AveExpr) using lm_qvalue(P.Value, X = AveExpr) [35, 36].

Expression-aware q-values (adj.P.Val.Within) were used as the primary false discovery rate (FDR) metric for inferential calls, because they account for the dependence of statistical power on expression level in RNA-seq data. Benjamini–Hochberg adjusted P values were retained for reporting and comparability.

Genes were considered differentially expressed in BA46 if adj.P.Val.Within < 0.05 and |log2 fold change| ≥ 0.26 (approximately a 20% change in expression). Because no genes in BA32 met this threshold, an exploratory criterion of nominal P < 0.05 and |log2 fold change| ≥ 0.26 was applied in this region. Results from BA32 should therefore be considered hypothesis-generating.

### Cross-region concordance analysis

Concordance of differential expression patterns between BA46 and BA32 was evaluated using the threshold-free rank-rank hypergeometric overlap approach (RRHO2) [37]. For each region, genes were ranked by a signed significance score defined as *−log10(nominal P value) × sign(log2 fold change)*. Nominal rather than adjusted P values were used because RRHO2 compares rankings rather than applying a significance threshold; multiple-testing adjustment does not improve a ranking and, in the ACC, where all expression-aware q-values were ≥ 0.999, would collapse it into ties. RRHO2 was applied to the ranked gene lists to identify regions of concordant upregulation and downregulation across rank thresholds. Overlap enrichment across rank cutoffs was evaluated using the hypergeometric test, and corresponding -log10(p-values) were summarized in RRHO2 heatmaps. Overlap between the regional gene lists (Venn diagrams) was tested with a one-sided hypergeometric test, using the 20,555 genes tested in both regions as the background; the expected overlap was calculated as the size of the DLPFC list multiplied by the proportion of background genes in the ACC list.

### Functional enrichment analysis

Gene lists stratified by direction of change (upregulated and downregulated) were submitted for pathway and ontology enrichment analysis using Metascape [38]. For each region, the upregulated and downregulated lists, defined using the region-specific differential expression criteria above (including |log2 fold change| ≥ 0.26; DLPFC, 155 upregulated and 67 downregulated genes; ACC, 247 upregulated and 380 downregulated genes, of which 155, 64, 167 and 294, respectively, mapped to Metascape gene identifiers), were analyzed together as a multi-list analysis, with all genes tested in that region as the enrichment background (20,826 genes in the DLPFC; 21,260 in the ACC, of which 15,827 and 16,026, respectively, mapped to the Metascape annotation library). Default settings were used (Metascape database of 2025-07-01; ontology sources KEGG Pathway, GO Biological Processes, Reactome Gene Sets, Canonical Pathways, CORUM, WikiPathways and PANTHER Pathway; P < 0.01, minimum overlap of 3 genes, enrichment factor > 1.5). P values were calculated from the cumulative hypergeometric distribution, and q-values were obtained using the Benjamini–Hochberg procedure. Enriched terms were hierarchically clustered using kappa similarity, with sub-trees of similarity > 0.3 defined as clusters. Multi-list enrichment heatmaps of the top 20 clusters and enrichment networks were generated in Metascape; in the networks, which included the most significant terms from each of the top 20 clusters (no more than 15 terms per cluster and 250 terms in total), terms with kappa similarity > 0.3 are connected by edges, and networks were visualized using Cytoscape [39] with node styling modified so that node size reflects enrichment q-value, and term labels were edited in Adobe Illustrator.

### Data visualization

Visualizations were generated in R using ggplot2 and ComplexHeatmap [40, 41]. Volcano plots display log2 fold change versus −log10(nominal P value), with genes highlighted using the region-specific significance criteria described above. Venn diagrams of overlapping differentially expressed genes were generated using the VennDiagram package [42]

Heatmaps were used to visualize covariate-adjusted effect sizes and subject-level expression patterns. Effect-size heatmaps displayed limma model-estimated log2 fold changes (HD vs CTL) for BA46 and BA32. For expression-pattern heatmaps, surrogate variables were regressed out of voom-transformed log2-CPM expression values using the cleaningY() function from jaffelab, preserving the diagnosis effect while removing variation captured by the surrogate variables [43]. Cleaned expression values were then z-score normalized gene-wise within each region for display [43].

### Data and code availability and reproducibility

Analyses were performed in R (v4.4.1; Bioconductor 3.20) using limma (v3.62.2), edgeR (v4.4.2), sva (v3.54.0), swfdr (v1.32.0), RRHO2 (v1.0), ggplot2 (v3.5.2), ComplexHeatmap (v2.22.0), VennDiagram (v1.7.3), jaffelab (v0.99.34), and supporting packages. Differential expression output tables reported both adj.P.Val (Benjamini-Hochberg) and adj.P.Val.Within (expression-aware q-values), with BA46 inference based on adj.P.Val.Within as specified above. Analysis scripts, figure-generation code, and full session information (including package versions) are available in the project repository (***https://github.com/LoganLab-umass/hoarding_bulkRNAseq***) and archived logs. Code development and verification of methods documentation were assisted by Claude Code using Opus 4.5 (Anthropic, 2025), and all outputs were reviewed and validated by the authors.

## 3. Results

### Brain region-specific transcriptomic alterations associated with hoarding disorder in ACC and DLPFC

To investigate transcriptional changes associated with HD, we performed bulk RNA-sequencing of tissue homogenates from the ACC (BA32) and DLPFC (BA46) of donors with HD and matched unaffected comparison subjects. Differential expression was evaluated separately in each region. In the DLPFC, 222 differentially expressed genes (DEGs) met the primary significance criteria (expression-aware q < 0.05 and |log2 fold change| ≥ 0.26), including 155 upregulated and 67 downregulated genes (**Fig 1a**). In the ACC, no genes met the primary FDR threshold; an exploratory analysis using nominal P < 0.05 and |log2 fold change| ≥ 0.26 identified 627 genes, including 247 upregulated and 380 downregulated genes (**Fig 1b**). Hierarchical clustering of these genes separated HD and comparison subjects in the ACC (Fig 1b), whereas DLPFC subjects did not cluster strictly by diagnosis (Fig 1a). Within-group variability appeared greater in the DLPFC than in the ACC for both HD and comparison subjects. In both regions, the female subjects also appeared to show expression patterns distinct from those of the male subjects. Because the sample is small and includes only one female subject per group, we cannot determine whether HD is associated with sex-specific transcriptional alterations, or whether such differences reflect factors intrinsic to hoarding pathology, biological sex, or a combination.

**Figure 1.**
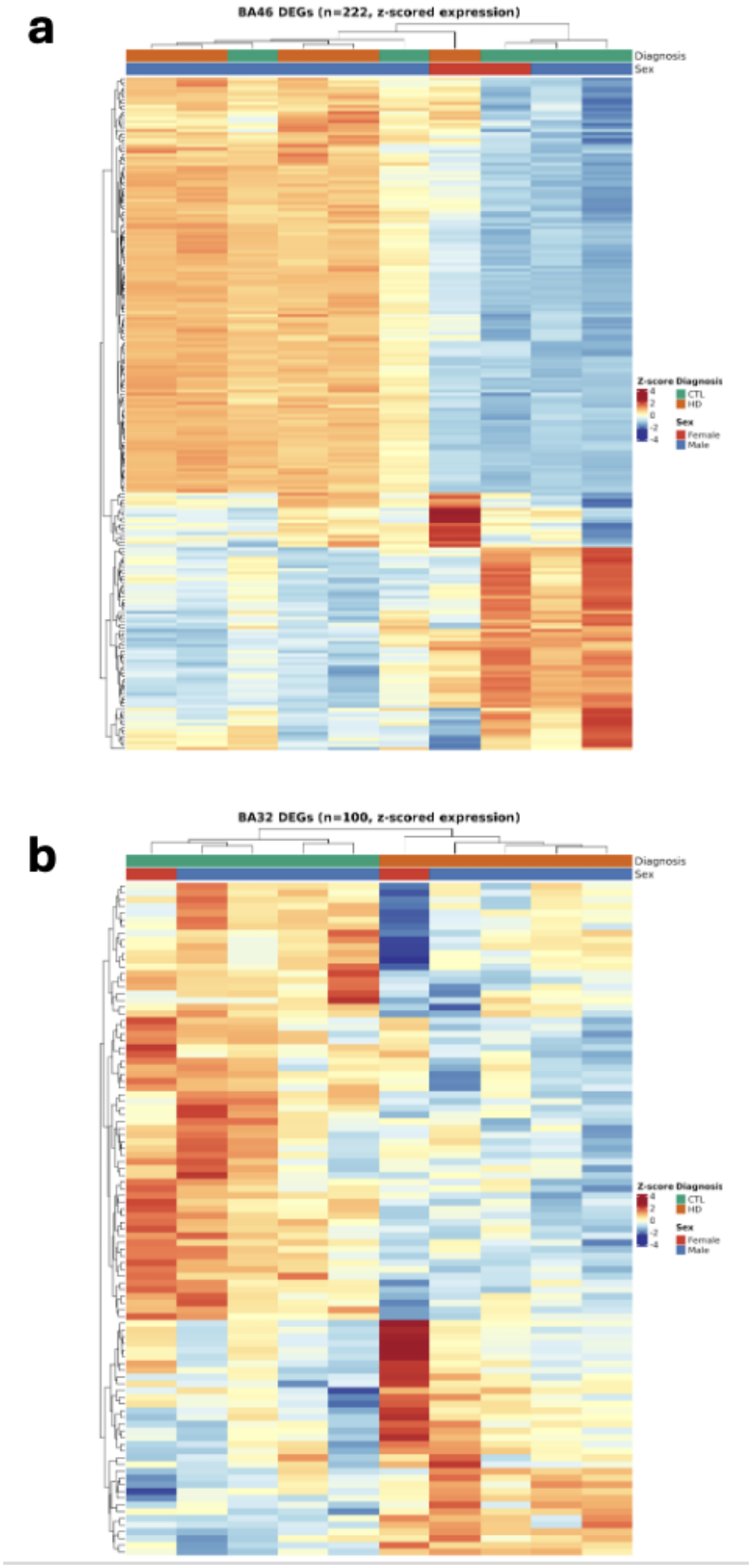
Hoarding disorder is associated with transcriptional alterations in the DLPFC and ACC. Heatmaps of z-scored expression for differentially expressed genes (DEGs) in each region; columns are subjects, annotated by diagnosis and sex. In the dorsolateral prefrontal cortex (DLPFC; BA46), 222 DEGs were identified (expression-aware q < 0.05 and |log2FC| ≥ 0.26), including 155 upregulated and 67 downregulated (**a**). In the anterior cingulate cortex (ACC; BA32), an exploratory analysis identified 627 genes (nominal P < 0.05 and |log2FC| ≥ 0.26), including 247 upregulated and 380 downregulated; the top 100 genes by nominal P are shown (**b**).

We next examined the biotype composition of genes meeting the region-specific criteria above (Fig 2c-d). In the ACC exploratory gene list, 58.2% of genes were protein-coding, 34.9% were long non-coding RNA (lncRNA), and the remainder consisted of pseudogenes and miscellaneous biotypes. In the DLPFC FDR-significant gene list, 95.5% of genes were protein-coding, 4.1% were long non-coding RNAs, and 0.5% were pseudogenes. Because the ACC list is nominal and the DLPFC list is FDR-controlled, these biotype proportions should be interpreted as descriptive summaries of the region-specific gene lists rather than definitive evidence of regional differences in biotype involvement.

**Figure 2.**
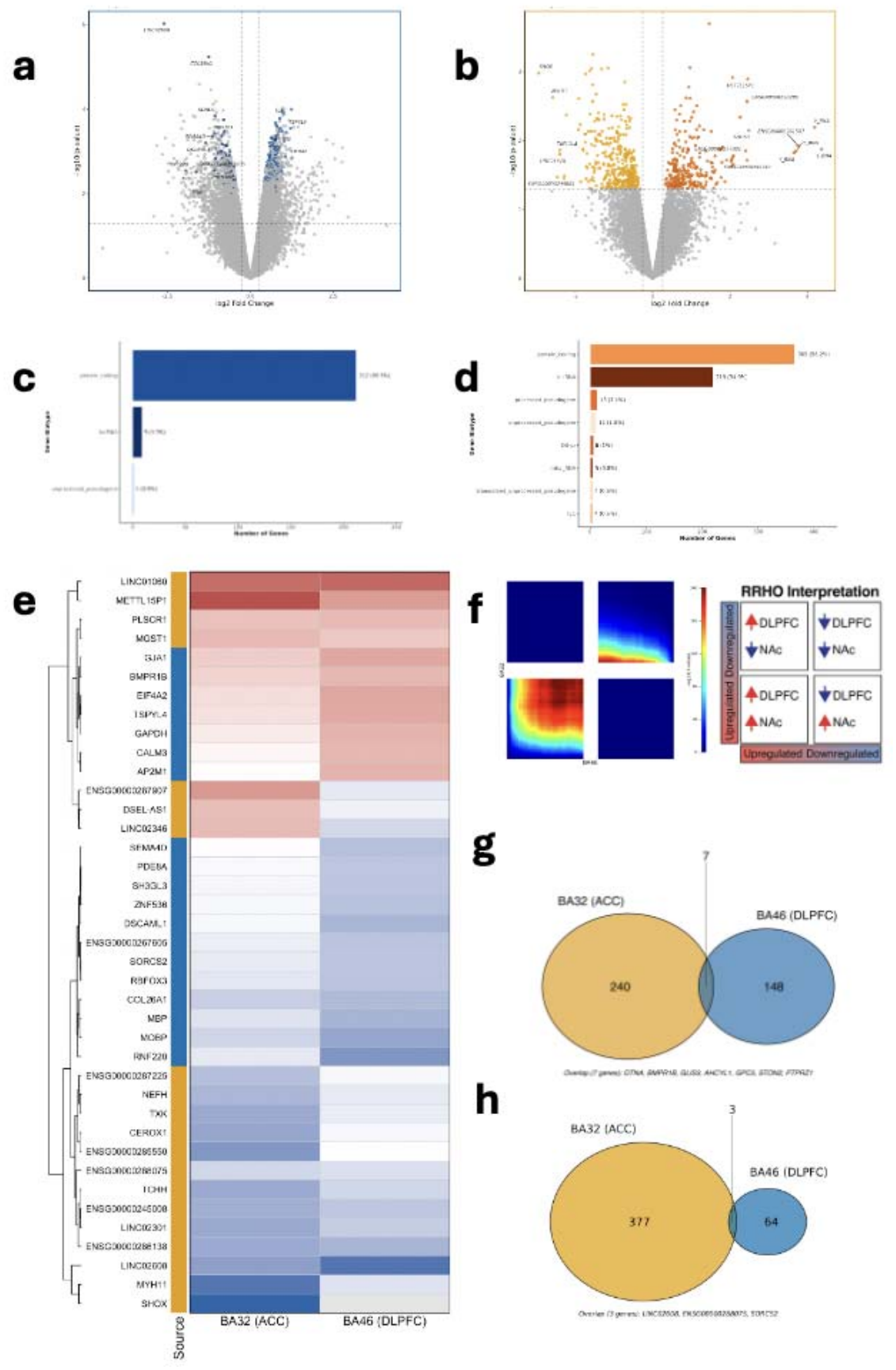
Characterization of convergent and divergent gene expression patterns of the ACC and DLPFC in hoarding disorder. Volcano plots of differential expression in the DLPFC (blue) (**a**) and ACC (orange) (**b**). Biotype classification of differentially expressed transcripts in the DLPFC (**c**) and ACC (**d**). Heatmap of log2 fold changes in both regions for the top 20 DEGs from each region (ranked by |log2FC| in the DLPFC and by nominal P in the ACC; 39 unique genes, because LINC02608 ranked in the top 20 in both regions) (red, upregulated; blue, downregulated); the source column indicates the region in which each gene was selected (**e**).

Among the most significantly upregulated genes in the ACC exploratory set were the protein-coding genes PLSCR1 and MGST1, which are involved in membrane phospholipid remodeling, apoptosis, and protection from reactive oxygen species. The pseudogene METTL15P1 and the lncRNAs LINC01060, ENSG00000287907, DSEL-AS1, and LINC02346 were also highly upregulated, although their functions remain poorly characterized. Among the most significantly downregulated genes in the ACC were those involved in neurofilament assembly (NEFH), interferon signaling (TXK), mitochondrial complex I function (lncRNA CEROX1), vascular smooth muscle contraction (MYH11), neurodevelopment (SHOX), and keratin crosslinking (TCHH). The lncRNAs ENSG00000285550, ENSG00000288075, ENSG00000245008,

LINC02301, ENSG00000286138, and LINC02608 were also highly downregulated. In the DLPFC, the most upregulated genes (FDR significant) included protein-coding genes related to gap junction function (GJA1), dendrite growth (BMPR1B), mRNA translation (EIF4A2), nucleosome assembly (TSPYL4), glycolysis (GAPDH), calmodulin function (CALM3), and clathrin-mediated endocytosis (AP2M1). Conversely, downregulated genes included protein-coding genes involved in nervous system development (ZNF536, DSCAML1), axonal growth (SEMA4D, SORCS2), synaptic vesicle uncoating (SH3GL3), extracellular matrix organization (COL26A1), myelin sheath stabilization (MBP, MOBP), intracellular signaling (PDE8A, RNF220), and mRNA splicing (RBFOX3), as well as the lncRNA ENSG00000267605 (**Fig 2a-b, 2e**; full ranked results provided in **Supplementary Table 2**).

### Cross-regional concordance of DLPFC and ACC transcriptional alterations in hoarding disorder

The largely distinct sets of DEGs in the DLPFC and ACC suggest that hoarding pathology may involve region-specific molecular changes. To assess cross-regional patterns independent of significance thresholds, we used RRHO2 to compare genome-wide differential expression rankings between the DLPFC and ACC. We observed strong concordance for genes upregulated in both regions and for genes downregulated in both regions (Fig 2f). Little discordance was observed, indicating that few genes changed in opposite directions across regions. Comparing the ACC exploratory gene list with the DLPFC FDR-significant gene list, 7 genes were upregulated in both regions. These included regulators of synapse stabilization (DTNA), neuronal development and repair (BMPR1B), neurotransmission and ion channel function (AHCYL1, STON2), astrocyte-mediated synapse maturation, autophagy, and neurogenesis (GPC5, GLIS3), and oligodendrocyte survival and remyelination (PTPRZ1) (**Fig 2g**). Three genes were downregulated in both regions: SORCS2, a transmembrane receptor involved in BDNF signaling that also supports amino acid transporter function required for protection against oxidative and excitotoxic damage, and two lncRNAs of unknown function (LINC02608, ENSG00000288075) (**Fig 2h**). Given 20,555 genes tested in both regions, approximately 1.8 genes would be expected to be upregulated in both lists by chance (observed 7; hypergeometric P = 0.002) and 1.2 to be downregulated in both (observed 3; P = 0.11).

Rank-rank hypergeometric overlap (RRHO2) map comparing DLPFC and ACC differential expression (genes ranked by −log10 nominal P × sign of log2 fold change); signal in the lower-left and upper-right quadrants indicates concordant upregulation and downregulation, respectively, in both regions (**f**). Venn diagrams of genes upregulated (**g**) and downregulated (**h**) in both the DLPFC and ACC; 7 genes were upregulated and 3 genes were downregulated in both regions.

### Pathway enrichment analysis implicates synaptic organization and immune signaling in HD

To further characterize the biological functions of genes altered in HD, we performed pathway enrichment analysis separately for up- and downregulated genes in each region (Fig 3). In the ACC, upregulated genes were enriched for pathways related to cell development and differentiation (atrioventricular canal development, mesenchymal cell proliferation), cytokine and intracellular signaling (IL-6 family signaling; JAK-STAT signaling and ARTD family members), and apoptosis. Downregulated genes in the ACC were enriched for extracellular matrix (ECM) and cytoskeletal organization (intermediate filament organization, miRNA targets in ECM and membrane receptors, ECM-receptor interaction), cell-cell communication and contractility (arrhythmogenic right ventricular cardiomyopathy), and cellular metabolism (mevalonate arm of cholesterol biosynthesis, oxygen transport). In contrast to the ACC, most enriched pathways in the DLPFC were associated with upregulated genes. These included pathways related to synaptic function and membrane trafficking (vesicle-mediated transport, signaling by Rho GTPases, clathrin-dependent endocytosis, dendrite morphogenesis), neuronal differentiation (cell morphogenesis involved in neuron differentiation), and immune signaling (adaptive immune system, CLEC7A [Dectin-1] induces NFAT activation). Notably, pathways related to cell projection and synapse organization were enriched among both up- and downregulated genes in the DLPFC, suggesting complex synaptic alterations in HD.

**Figure 3.**
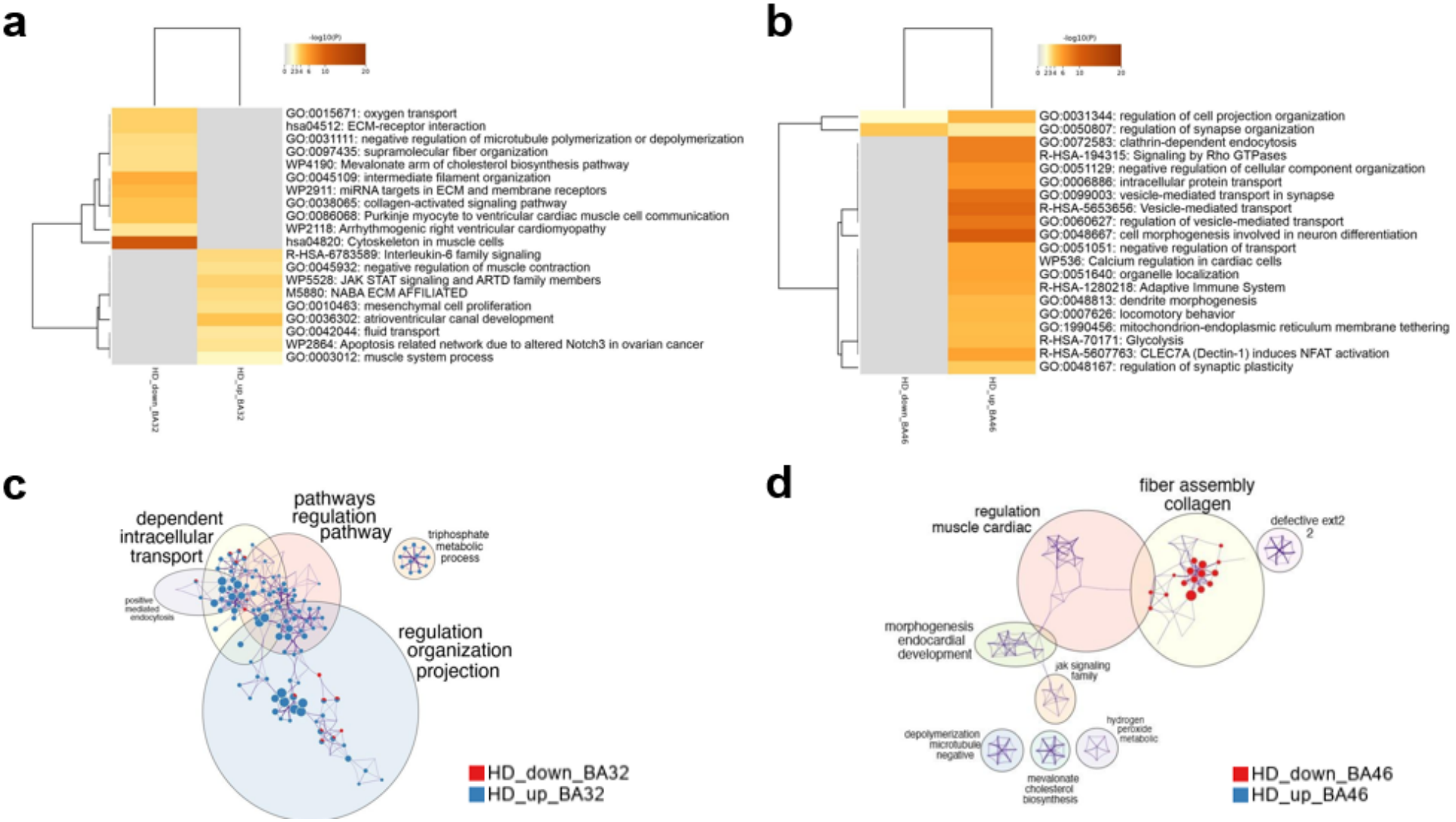
Brain region-specific enriched pathways in hoarding disorder. Heatmaps of enrichment significance (−log10 P) for the top terms enriched among up- and downregulated genes in the ACC (**a**) and DLPFC (**b**). Metascape enrichment networks of terms enriched among up- and downregulated genes, visualized in Cytoscape, for the ACC (**c**) and DLPFC (**d**). Each node is a pie chart sized by the significance of term enrichment (−log10 q-value; weakly enriched terms appear as very small nodes), with slices colored by the gene list contributing to the term (upregulated, blue; downregulated, red). Terms with a kappa similarity score > 0.3 are connected by edges.

To visualize relationships among enriched terms, we constructed enrichment networks in which similar terms are connected and grouped into clusters (Fig 3c-d). In the DLPFC, combined up and down-regulated transcripts revealed key networks involved in triphosphate metabolic processes, organization and projection, positive mediated endocytosis, intracellular transport, and pathway regulation. In the ACC, key clusters identified were involved in fiber assembly collagen, regulation of cardiac muscle, morphogenesis, JAK signaling, hydrogen peroxide metabolism, mevalonate/cholesterol biosynthesis, and microtubule depolymerization.

## 4. Discussion

Hoarding disorder is a prevalent psychiatric condition associated with dysregulation of the fronto-cingulate network [3, 8, 44]. Previous studies indicate that neuromodulation of regions implicated in hoarding pathophysiology, including the DLPFC, may provide symptom relief, although data on long-term efficacy are limited [18, 19]. While circuit-level treatments continue to be explored, few studies have investigated cellular and molecular targets for therapeutic intervention, and there are currently no FDA-approved medications for HD. The current study begins to address this gap by characterizing transcriptomic alterations in the ACC and DLPFC of subjects with HD.

We find that HD is associated with transcriptional alterations in the DLPFC, with 222 genes differentially expressed at FDR < 0.05, whereas no genes in the ACC met this threshold. This regional pattern resembles findings in obsessive-compulsive disorder (OCD), of which hoarding was formerly considered a symptom subtype and which now shares the DSM-5 obsessive-compulsive and related disorders category with HD. A postmortem transcriptomic study of OCD found ∼200 differentially expressed genes in some brain regions and few in others [25]. It is therefore possible that transcriptomic changes in HD, as in other obsessive-compulsive and related disorders, are subtle and regionally restricted, although the null result in the ACC may also reflect limited statistical power.

Consistent with findings in other neuropsychiatric disorders, we find that HD is associated with differential expression of synapse-associated genes [25, 45]. In both the ACC and DLPFC of subjects with HD, *DTNA,* which encodes the synaptic scaffold protein α-dystrobrevin, and *STON2*, which encodes the clathrin-mediated endocytosis adaptor stonin 2, were upregulated. α-Dystrobrevin is a component of the dystrophin-associated protein complex at the postsynapse that supports synaptic transmission, and increased α-dystrobrevin has been reported in the DLPFC in bipolar disorder [46]. Stonin 2 mediates endocytosis and vesicle recycling, and genetic variation in STON2 has been associated with schizophrenia [47]. Together, these findings suggest that HD may be associated with altered synaptic structure and neurotransmission in brain regions involved in executive function and emotion regulation.

Further supporting a role for altered synaptic function in HD, *GJA1* was among the most upregulated genes in the DLPFC of subjects with HD. *GJA1* encodes connexin-43, which forms gap junctions that couple astrocytes into syncytia; these astrocytic networks modulate circuit activity, in part by promoting the clearance of neurotransmitters and ions from the synapse [48]. Altered connexin-43 expression has been reported in several psychiatric conditions, including major depressive disorder and schizophrenia, and in rodent models increased connexin-43 activity drives prefrontal circuit dysfunction and associated behavioral disturbances [49–51]. Notably, DTNA and GJA1 are highly expressed in astrocytes, as are several other astrocyte-related genes upregulated in both regions (GPC5, GLIS3, AHCYL1, BMPR1B, and PTPRZ1), highlighting a potential role for astrocytes in hoarding pathology [52]. This pattern could reflect astrocyte-specific transcriptional changes, such as astrocyte reactivity, or differences in the relative abundance of astrocytes and oligodendrocytes between groups. Additionally, *MOBP* and *MBP* were downregulated in the DLPFC. Diffusion tensor imaging has identified abnormal frontal white matter microstructure in patients with HD that correlates with symptom severity [53]. These observations raise the possibility of altered oligodendrocyte function in HD. Alternatively, white matter abnormalities in HD may arise secondarily to altered neurodevelopment rather than primarily from oligodendrocyte dysfunction. Hypogyrification of the temporal and occipital lobes has been reported in HD, and individuals with neurodevelopmental disorders such as ADHD have elevated rates of comorbid HD [54, 55]. Consistent with this, we observed downregulation of genes involved in neurodevelopment and associated with disorders like autism and schizophrenia, including *ZNF536* and *DSCAML1* in the DLPFC and *SHOX* in the ACC exploratory gene set. ZNF536 is a zinc finger transcriptional regulator that negatively regulates neuronal differentiation [56]. Similarly, *DSCAML1* encodes a cell adhesion molecule that guides the assembly of neuronal networks and synapses [57]. *SHOX* encodes a homeobox transcription factor, and copy number variants of *SHOX* have been associated with autism spectrum disorder among other neurodevelopmental conditions [58]. Collectively, our findings suggest that altered neurodevelopment-related genes may contribute to hoarding pathology.

Beyond synaptic and neurodevelopmental genes, we also identified differential expression of genes involved in cellular metabolism, oxidative stress responses, and neuroimmune signaling in HD. In the ACC exploratory gene set, downregulated genes were enriched for the mevalonate arm of cholesterol biosynthesis, consistent with a growing literature implicating altered brain mevalonate and cholesterol homeostasis in neuropsychiatric disorders, including autism [59, 60]. The ACC exploratory set also included upregulation of *MGST1*, a microsomal glutathione transferase involved in the cellular response to reactive oxygen species (ROS). *MGST1* has been proposed as a biomarker for major depressive disorder, and its upregulation may reflect increased ROS production or a greater demand for oxidative detoxification in HD [61]. Conversely, both regions showed downregulation of the receptor *SORCS2* which supports neuronal cysteine uptake for antioxidant defense and also regulates growth cone collapse, dendritic spine density, and BDNF-dependent plasticity. Previous studies have implicated *SORCS2* in bipolar disorder, schizophrenia, and ADHD, and its downregulation may indicate altered synaptic function or increased vulnerability to oxidative stress [62, 63].

Oxidative stress and neuroinflammation are closely and bidirectionally linked, and both have been implicated in neuropsychiatric conditions [64, 65]. In HD, we identified enrichment of inflammatory signaling pathways, including IL-6 family signaling in the ACC and CLEC7A (Dectin-1) signaling in the DLPFC, although the latter term was driven by calmodulin and calcineurin genes (CALM1, CALM3, PPP3CB) shared with neuronal calcineurin–NFAT signaling rather than by CLEC7A itself. Microglia, the brain’s resident immune cells, release IL-6 and other pro-inflammatory cytokines in response to physiological stress, and elevated cerebrospinal fluid IL-6 levels have been reported in several psychiatric conditions [66–69]. Dectin-1 is a C-type lectin receptor expressed by microglia whose role in neuroinflammation is complex and context-dependent [70]. In preclinical models of depression, Dectin-1 signaling reduces brain levels of pro-inflammatory cytokines associated with depressive-like behavior, suggesting a neuroprotective role [71]. Enrichment of pathways with both pro- and anti-inflammatory roles may indicate a neuroimmune component of HD pathology that warrants further investigation.

Several limitations should be considered when interpreting these results. First, our HD post-mortem tissue is scarce and our cohort included only five HD subjects and five unaffected comparison subjects, limiting statistical power [72]. Because of the small sample, ACC findings were based on a nominal significance threshold and should be considered exploratory, and none of our findings have yet been replicated in an independent cohort. Because 21,260 genes were tested in the ACC, approximately 1,063 would be expected to reach nominal P < 0.05 by chance alone; the 627 genes identified therefore cannot be distinguished from chance as a set, and individual ACC findings require replication. Second, the cohort included only one female subject per group, so we could not assess whether transcriptional alterations in HD differ by sex. Third, postmortem studies are subject to potential confounding by factors such as psychiatric and medical comorbidities, medication exposure, substance use, and agonal state, which we could not fully account for with five subjects per group. Finally, the paucity of prior molecular studies of HD makes it difficult to contextualize our findings. Future studies in larger, independent cohorts are needed to validate and extend these preliminary findings.

In conclusion, in what is to our knowledge the first transcriptomic study of postmortem brain tissue in HD, we report transcriptional alterations in the DLPFC and, in exploratory analyses, the ACC. These alterations were most robust in the DLPFC, and implicated genes and pathways related to synaptic function, neurodevelopment, and neuroimmune signaling. Future studies in larger cohorts, including additional brain regions and cell type-resolved approaches, will be needed to determine whether these alterations are central to HD pathology.

## Acknowledgements

Human postmortem brain tissue was obtained from the NIH NeuroBioBank, especially the contributing repository in the Department of Psychiatry, University of Pittsburgh, Pittsburgh, PA, USA. We thank the donors and their families, whose generosity made this research possible. Resources provided by startup funds from the Department of Psychiatry and Behavioral Sciences at the University of Massachusetts Chan Medical School, Worcester, MA, USA.

## Conflicts of Interest

R.W.L. is a paid consultant for Alkermes, Inc. and serves as a scientist at Cythera Bio. Neither company had any role in the design, conduct, analysis, or funding of this study, or in the decision to publish. All other authors declare no competing interests.

## Notes

### Competing Interest Statement

The authors have declared no competing interest.

